# Sex-specific invasion of macrophages into the Drosophila brain

**DOI:** 10.64898/2026.12.21.775720

**Authors:** Dominik Funke, Ole Stegink, Bente Winkler, Julia Schmidt, Christian Klämbt

## Abstract

The nervous system is protected from pathogens by the blood-brain barrier (BBB). Additionally, the BBB restricts access of peripheral immune cells. However, severe neuroinflammatory conditions can result in a compromised blood-brain barrier and concomitant immune cell entry into the brain parenchyma. How this infiltration is controlled and to what extent invading immune cells contribute to pathology remains poorly understood. Here we use a Drosophila neuroinflammation model to investigate the mechanisms underlying infiltration of immune cells into the brain. We find an increased macrophage invasion of the male brain. These sex-specific differences of infiltration rate arise at the level of the BBB, where the interaction between perineurial and subperineurial glial cells establishes the sex-specific infiltration bias. In order to further identify the underlying mechanisms, we performed a cell type specific knockdown screen. Our data show that the barrier permeability for macrophages can be modulated in a sex-specific manner by systemic factors as well as brain specific factors. Systemic signals include the steroid hormone ecdysone whereas the TGF-β orthologue Myoglianin is a prominent brain-specific signal that modulates ecdysone-receptor expression in a sex-specific manner. Thus, the modulation of ecdysone function by TGF-β signaling likely explains sex-specific differences in the BBB.

## Introduction

The immune system provides animals with a general, evolutionarily conserved ability to cope with pathogen infections and inflammations. In different animal species the immune response is linked to specific cell types. In Drosophila, the primary systemic immune cells are the hemocytes, the majority of which are migratory phagocytes or macrophages, lamellocytes and crystal cells (Davidson & Wood, 2020; Gold & Brückner, 2015; Wood & Martin, 2017). They establish the cellular branch of the innate immune response. In macrophages, two core immune pathways, the Toll and the immune deficiency (IMD) pathway, activate the expression of antimicrobial peptides that establish an efficient humoral response to procaryotes. The Toll pathway is activated by Gram-positive bacteria and fungi whereas the IMD pathway is mainly activated by Gram-negative bacteria (Hanson & Lemaitre, 2020).

Interestingly, not all tissues of an animal are equally well accessible to pathogens and immune cells. In particular, the central nervous system (CNS) is well separated from the circulatory system by the blood-brain barrier (BBB) which depending on the animal species is either formed by glial or endothelial cells (Bundgaard & Abbott, 2008; Daneman & Prat, 2015; Limmer et al., 2014; Zlokovic, 2008). In Drosophila, the BBB is established by two different glial cell types and a thick extracellular matrix at the outermost side of the CNS, the neural lamella. The subperineurial glial (SPGs) cells form occluding septate junctions that efficiently block paracellular transport. Interestingly, the subperineurial glia are generated during embryonic development and stay in place until adulthood. During the enormous growth of these cells during larval and pupal development, the cells become polyploid. The second cellular element of the BBB is formed by the perineurial glial cells. These mitotically active cells are found between the neural lamella and the subperineurial glia. They express a large number of transporters and are thought to organize uptake of metabolites from the hemolymph into the nervous system (Volkenhoff et al., 2015).

Due to its efficient separation from circulation and hence specialized access by the peripheral immune system, the nervous system can be partially considered as an immune-privileged organ (Kobeissy & Salzet, 2026; Niederkorn, 2006). Thus, additional cellular defense mechanisms evolved to cope with infections and the removal of cellular debris within the CNS. In vertebrates, microglia, a cell type originating from the fetal yolk sac, migrates into the developing nervous system to perform immune surveillance and to clear superfluous cells and projections (Saijo & Glass, 2011). In invertebrates, glial cells phagocytose dying neurons and cellular debris to promote tissue homeostasis (Hilu-Dadia & Kurant, 2020; Jay et al., 2026; Logan et al., 2012). These local clearance mechanisms are generally sufficient in a healthy animal, but can become overloaded in case of infection or during neurodegenerative or autoimmune diseases.

In vertebrates, such insults can trigger the extravasation of circulating lymphocytes and macrophages across the BBB into the brain parenchyma, which will clear pathogens and cellular debris (Engelhardt & Ransohoff, 2012; Vestweber, 2015). In invertebrates, it was previously thought that solely CNS glial cells clear cellular debris, whereas macrophages fight pathogens only in the hemolymph (Awasaki & Ito, 2004; Doherty et al., 2009; Gold & Brückner, 2015; MacDonald et al., 2006; Tasdemir-Yilmaz & Freeman, 2014). Interestingly, macrophages share molecular similarities with glia and both cell types require expression of the transcription factor Glial cells missing for their specification (Bernardoni et al., 1997; Gold & Brückner, 2015; Lebestky et al., 2000; Trébuchet et al., 2019). Moreover, both cell types express specific receptors to recognize apoptotic cells or bacteria: Draper, Simu as well as several peptidoglycan recognition proteins (PGRPs) that can activate the IMD pathway (Awasaki et al., 2006; Hilu-Dadia & Kurant, 2020; Kurant et al., 2008; MacDonald et al., 2006; Winkler et al., 2021).

Drosophila macrophages show prominent migratory cell behavior that is linked to the Drosophila PDGF/VEGF receptor homolog (Pvr) (Bond & Foley, 2009; Wood et al., 2006). They also exhibit invasive properties and can cross tissue barriers including the BBB upon an inflammatory stimulus (Akhmanova et al., 2022; Brückner et al., 2004; Duchek et al., 2001; Thuma et al., 2018; Valoskova et al., 2019; Winkler et al., 2021). However, the invasion of the CNS is only possible in a temporally restricted manner. Upon activation of glial IMD activity, macrophages only invade the brain during the first hours after puparium formation. During this time window, ecdysone triggered histolysis begins leading to a disintegration of all larval tissues including the gut (Baehrecke, 1996). Thus, during early pupal stages, bacteria have a higher chance to escape from the gut to possibly invade the remaining tissues. Concomitantly, ecdysone triggers motility of macrophages during exactly this period (Baehrecke, 1996; Sampson et al., 2013). In addition, the ECM that surrounds the entire nervous system is remodeled during early pupal development which contributes to the invasion process (Meyer et al., 2014; Winkler et al., 2025).

In addition, the immune response shows sex-specific differences in both vertebrates as well as in invertebrates (Belmonte et al., 2020; Hoffmann et al., 2023; Klein & Flanagan, 2016; Vincent & Dionne, 2021). In respect to neuroinflammation, these differences may reside in the immune cells or may stem from differences in the BBB protecting the nervous system. However, the exact mechanisms for these differences remain largely unknown and also highly depend on the context.

In adult Drosophila, females have a higher number of phagocytes than males and show sex-specific differences in the response to bacterial infection (Duneau et al., 2017). Moreover, ablation of hemocytes does not eliminate the sexual dimorphism in resistance to bacterial infection highlighting the relevance of immune signaling and further experiments demonstrated sex-specific differences in Toll pathway activity (Duneau et al., 2017).

Sex-specific differences are also evident at the overall morphological level. Females are significantly larger and heavier than males in both larval/pupal as well as adult stages (Millington et al., 2021; Rideout et al., 2015). Likewise, brain size is distinct in male and female larvae. While a female larval CNS harbors about 14,000 neural cells of which 3,860 (±3.4%) are glial, a male larval CNS has only about 13,500 neural cells of which 4,015 (±2%) are glial (Jiao et al., 2022; Winding et al., 2023). Female and male adult brains both harbor around 140,000 neurons however, and only 331 sex-specific and 114 sexually dimorphic cell types have been described, comprising 4.8% of the male and 2.4% of the female central brain (Bates et al., 2025; Berg et al., 2026; Dorkenwald et al., 2024; Schlegel et al., 2024).

About 10% of the total CNS cell number are glial cells. In general, information on sex-specific differences is lacking (Bittern et al., 2021; Kremer et al., 2017). A notable example is in the sex-specific differences in BBB physiology. Here, a “male” identity of the BBB is necessary for normal male courtship behavior and feminization of the BBB by Transformer expression significantly reduces male courtship (Hoxha et al., 2013). Subsequent microarray analyses revealed several genes with sex-specific expression differences in males and females which resulted in the identification of DopR2, a male-enriched BBB transcript required for courtship in the SPGs (Lama et al., 2022; Love et al., 2023).

Here we demonstrate that sex-specific differences exist in a neuro-inflammation model caused by pan-glial immunity induction. We first show that macrophage invasion occurs at higher rates into the male brain upon induction of an inflammatory response caused by pan-glial *PGRP-LE* expression. The increased invasion rate is not due to sex-specific differences in *PGRP-LE* expression levels but rather due to differences in the BBB-forming subperineurial glia. To understand the molecular basis of this sex-specific difference, we conducted a small RNA-interference based genetic screen. The TGF-β-receptor Baboon (Babo) and its ligand Myoglianin (Myo), and the Ecdysone receptor (EcR)/Ultraspiracle (Usp) signaling are required to establish sex-specific differences in macrophage invasion. Importantly all signaling mechanisms converge on the control of cell survival in the interplay of perineurial and subperineurial glial cells.

## Results

### Macrophages preferentially invade into the male brain

We had previously shown that upon pan-glial *PGRP-LE* expression, macrophages invade the young pupal CNS 5-12 hours (h) after puparium formation (APF) (Winkler et al., 2021). In these experiments we noted a large variability in the number of invading macrophages, ranging from 50 to 400 macrophages per brain (Winkler et al., 2021). To test whether sex-specific differences might account for this variability, we determined the sex of the pupae using morphological criteria and Sex-lethal protein expression. Subsequent analysis revealed 2.6-fold higher invasion rates in the male brains upon glial *PGRP-LE* expression (*repo-Gal4*, *UAS-PGRP-LE*) compared to age matched female brains (**Figure 1A-C**). The increased invasion of the male brain can be detected as soon as macrophages are present in the brain starting at 5 h APF (**Figure 1D**).

**Figure 1:**
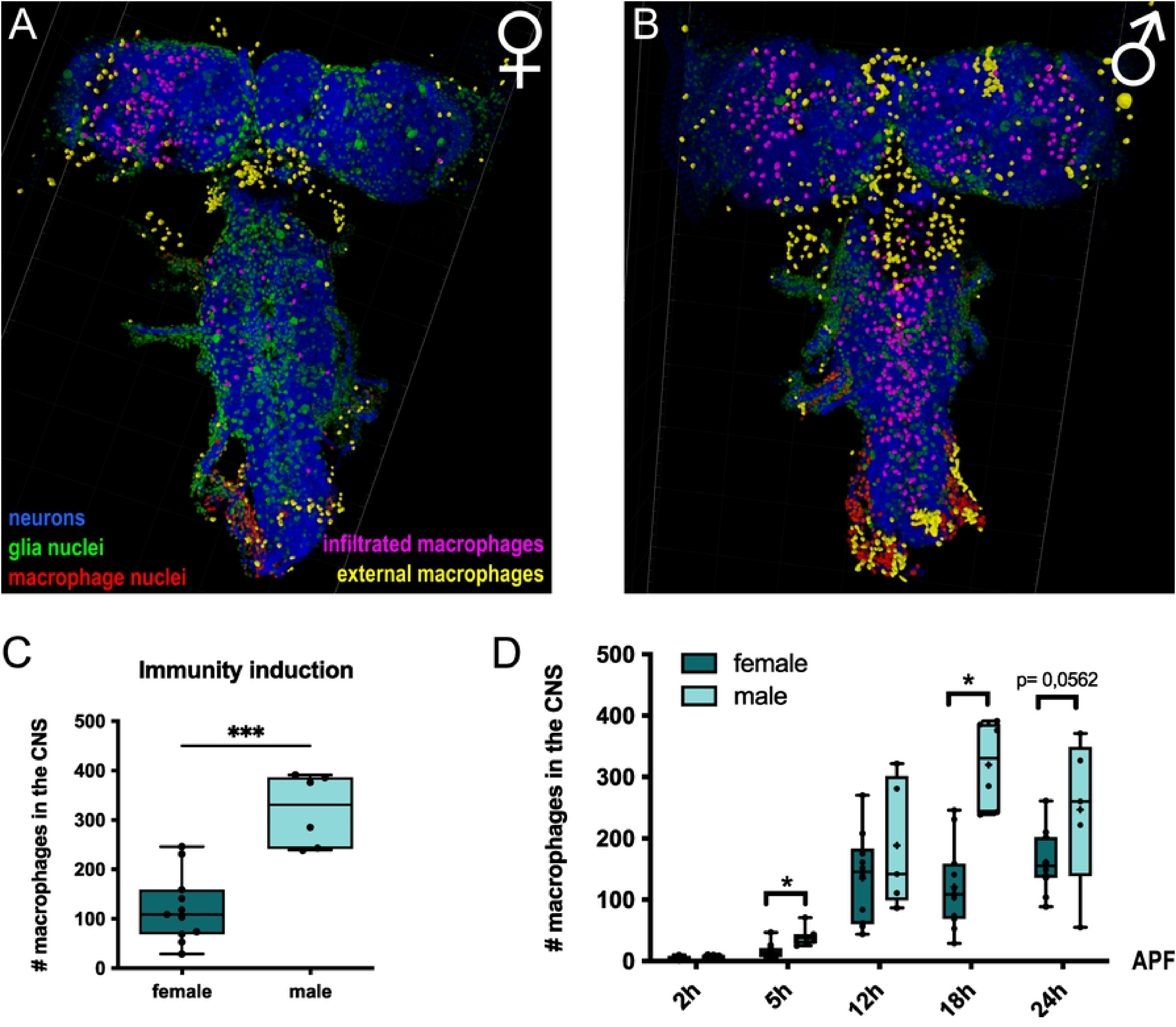
Macrophage invasion is stronger in males upon immunity induction. Pan-glial immunity induction (*repo-Gal4, UAS-PGRP-LE*) triggered infiltration of macrophages into the CNS is sexually dimorphic. CNS preparations were stained for neurons (α-HRP, blue), glial nuclei (α-Repo, green) and macrophages (*srpHemo-H2A-3xmCherry*, α-dsRed, red). Infiltrated macrophages are indicated by magenta isosurfaces, external macrophages are in yellow. (**A,B**) The number of infiltrating macrophages in the female pupal brain is lower compared to the number of infiltrating macrophages in male pupae at 18 h after puparium formation (APF). (**C**) Quantification shows a 2.6 x higher infiltration rate in males (n≥6). (**D**) The sex difference in the infiltration rate during pupal development. Male animals show significant higher infiltration at 5 h and 18 h APF. n = 5-12. p-values are: * ≤ 0.05; **≤ 0.01; *** ≤ 0.001, **** ≤ 0.0001; Mann-Whitney test.

### Increased macrophage invasion into the male brain is not due to dosage compensation

A trivial explanation of increased macrophage invasion could be increased expression of *PGRP-LE* due to dosage compensation mechanisms that activate transgenes harboring sequences from the X-chromosomal *white* locus in male flies (Conrad et al., 2012). We have therefore determined the expression levels of *PGRP-LE* by RT-qPCR upon pan-glial-specific Gal4-based expression in wandering third instar larvae, and in three pupal stages (0h APF, 4h APF, 8h APF, 16h APF) (**Figure 2A**). No difference in PGRP-LE mRNA expression can be noted before the onset of macrophage invasion. However, we noted a statistically significant difference in the PGRP-LE mRNA expression level in male and female brains dissected 8 and 16 h APF when macrophages have already invaded the nervous system (**Figure 2A**). This possibly is due to the detrimental effects of invading macrophages which cause immune response to further induce *PGRP-LE* expression (Cao et al., 2013; Winkler et al., 2021).

**Figure 2:**
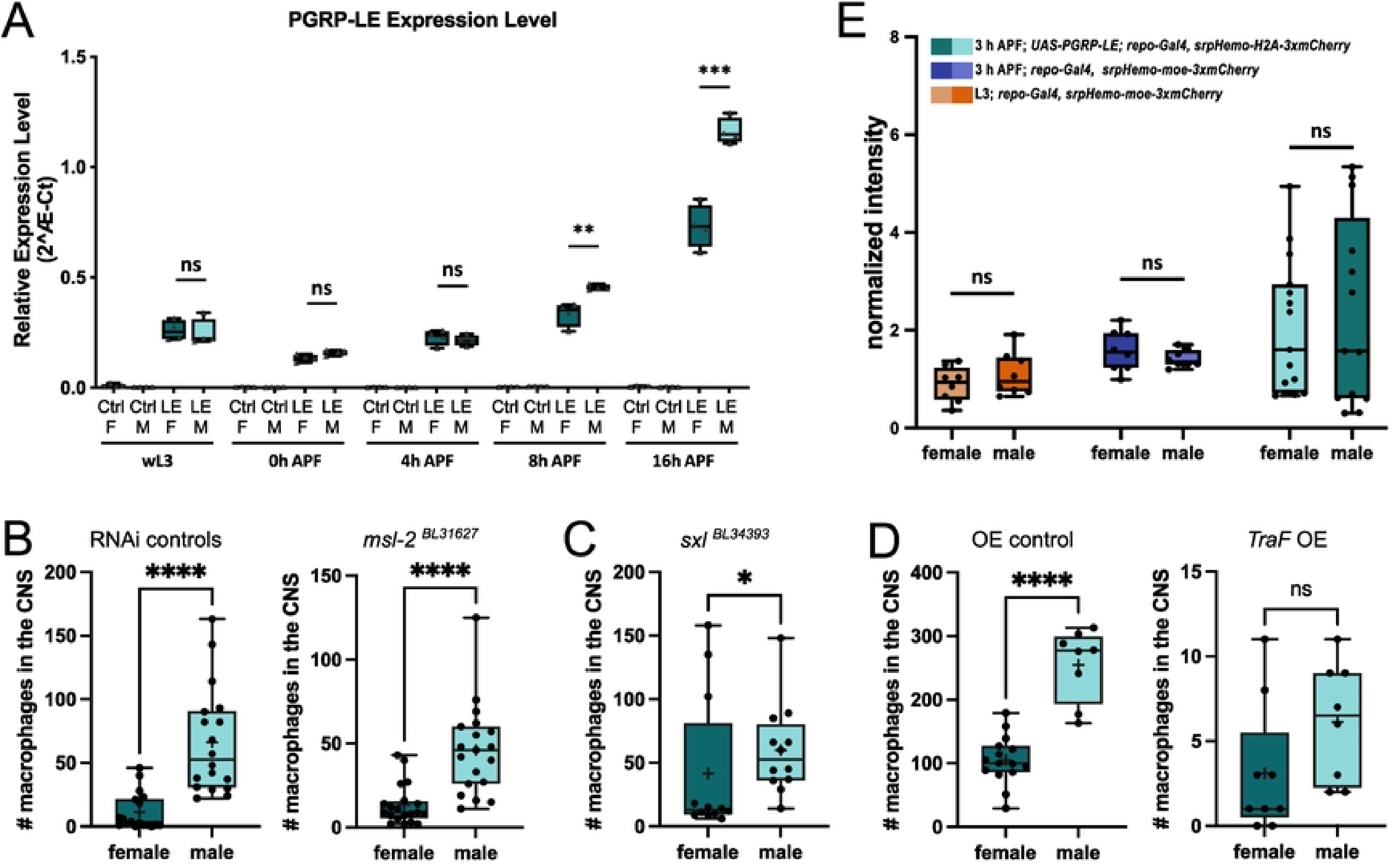
Glial intrinsic sex differences upon immunity induction are not influenced by dosage compensation. (**A**) RT-qPCR to determine *PGRP-LE* expression in the CNS of control animals and animals with pan-glial immunity induction. Timepoints are indicated. *PGRP-LE* expression does not differ between males and females until 4 h APF when macrophage infiltration has started. In older pupal stages increased *PGRP-LE* expression is detected in the male CNS (n = 4-8). (**B,C**) Quantification of macrophages infiltration upon immunity induction and concomitant pan-glial downregulation of *msl-2* or *Sxl* (17-24 h APF, *repo-Gal4, UAS-PGRP-LE, UAS-msl-2^dsRNA_BL31627^* (or *UAS-Sxl^dsRNA_BL34393^*)). Macrophages were labeled via *srpHemo-H2A-3xmCherry.* Upon *msl-2* knockdown a significant higher macrophage invasion is noted in males compared to females (n = 9-20). (**D**) Quantification of macrophages infiltration of brains upon immunity induction and concomitant expression the female-specific form of *transformer* (*traF*) (18 h APF, *repo-Gal4, UAS-PGRP-LE, UAS-traF*). An identical and reduced infiltration rate is observed in both sexes. n ≥ 8. (**E**) Dot blot analysis of macrophage abundance using mCherry expression as proxy (*srpHemo-moe-3xmCherry / srpHemo-H2A-3xmCherry,* n= 8-16). Males and females show equal numbers of macrophages. Statistics: t-test/ Mann-Whitney with p-values of * ≤ 0.05; **≤ 0.01; *** ≤ 0.001, **** ≤ 0.0001.

To further test whether dosage compensation might account for differential invasion of macrophages we silenced expression of the key subunit of the male-specific-lethal dosage compensation complex (encoded by *msl2* (Zhou et al., 1995)). Pan-glial expression of two independent RNAi strains did not alter the sex-specific difference in macrophage invasion (**Figure 2B, Figure S1**). In a complimentary set of experiments, we manipulated the sex determination pathway in glial cells by silencing of *Sex lethal* (*Sxl*), which slightly reduced the sexual infiltration difference (**Figure 2C**). Additionally, we feminized male glial cells by *traF* overexpression. This not only reduced invasion rates but also removed a sex-specific infiltration difference (**Figure 2D**). In summary, we conclude that dosage compensation mechanisms do not account for the sex-specific differences in macrophage invasion, but the cell intrinsic sex of the BBB is relevant.

### Increased macrophage invasion into the male brain is not due to macrophage number

Hemocyte number is known to scale with overall organismal growth and an experimentally forced decrease in body size is accompanied by a proportional reduction in the number of circulating hemocytes (Bakopoulos et al., 2020). Moreover, male Drosophila pupae and adult flies are smaller compared to females following an insulin-signaling dependent mechanism (Kleinhesselink et al., 2011; Millington et al., 2021; Rideout et al., 2015). This suggests that males have fewer hemocytes compared to females.

To test the relative numbers of macrophages in males and females in wild typic as well as immunity induction conditions, we followed a biochemical approach as bleeding and subsequent counting of macrophages turned out to generate highly variable results. We used a fly line expressing mCherry in all macrophages endogenously under the macrophage-specific *serpent* promoter (*srpHemo-moe-3xmCherry* or *srpHemo-H2A-3xmCherry* (Gyoergy et al., 2018)) and generated cell extracts from staged male or female third instar larvae and 3 h APF pupae. Subsequent dot blot analyses revealed no significant sex-specific differences in the relative number of macrophages, neither in wandering third instar larvae nor in 3 h APF old pupae (**Figure 2E**). However, we noted a slightly larger and more variable number of macrophages from males and females with immunity induction. In all conditions the macrophage number is not specifically different in males and females thus unlikely to account for the increased invasion rate into the male brain.

### Sexual dimorphic macrophage invasion depends on subperineurial glial cells

Pan-glial induction of the immunity response triggers macrophage invasion of the brain (**Figure 3A,B**). To determine the relevant glial cell type for the sex difference, we blocked *Gal4*-based expression of *PGRP-LE* in different glial cell types using different *Gal80* expressing lines. The following Gal80 strains were used: *nrv2-Gal80* directs expression of Gal80 in all cortex and ensheathing glia (Winkler et al., 2021), *tret1-Gal80* directs expression in perineurial glia and some neurons (Winkler et al., 2021), and *moody-Gal80* directs expression of Gal80 in all subperineurial glia and some ensheathing glial cells (Kottmeier et al., 2020).

**Figure 3:**
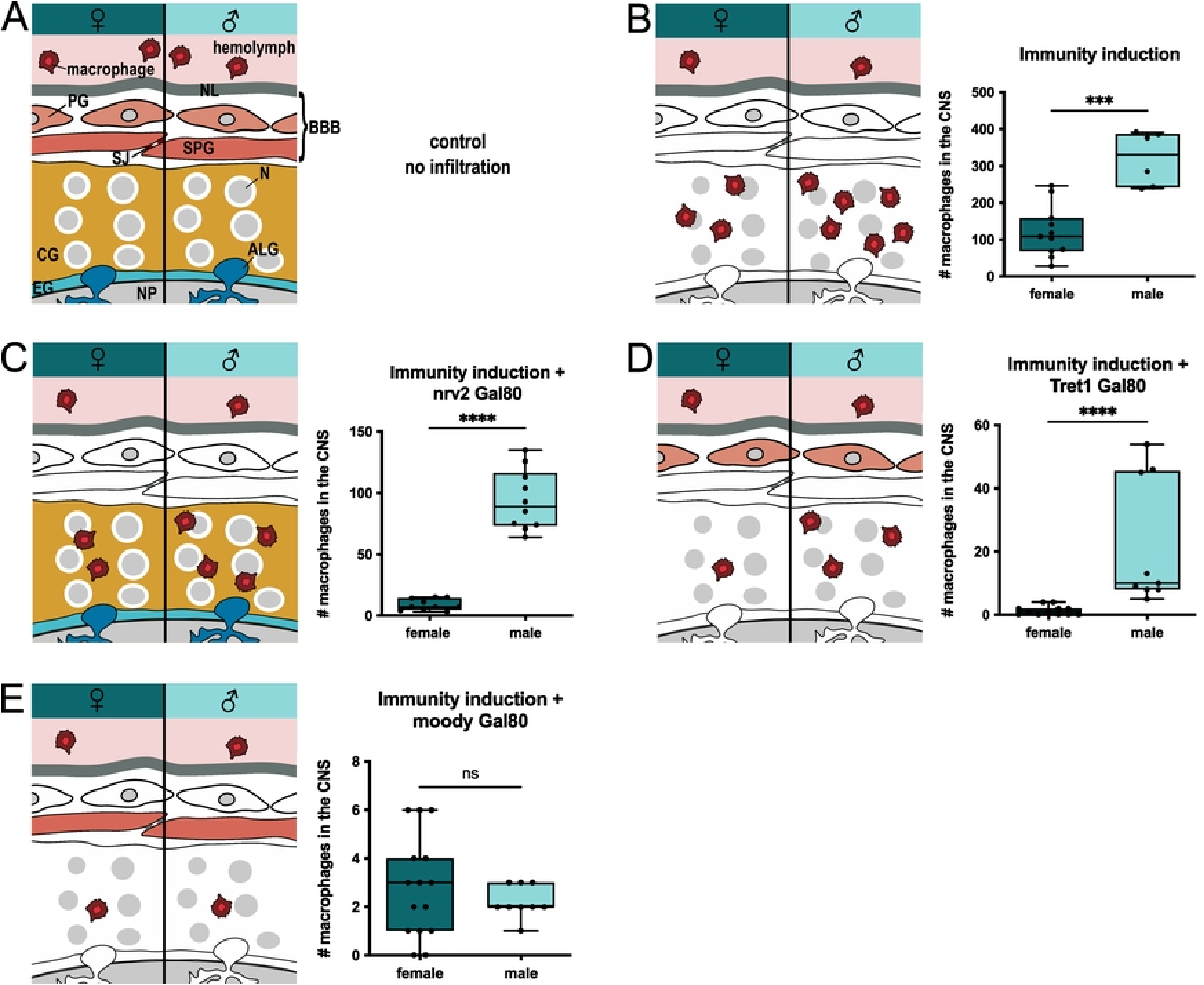
Sexual dimorphism is shaped by SPGs. Schematics and quantification of macrophage infiltration of 18 h APF animals. Panglial immunity induction is restricted via *Gal80* expression (represented by whitened cells in schematics). (**A**) In control animals macrophages are excluded from the brain parenchyma. (**B**) Upon pan-glial immunity induction significant higher macrophage infiltration is detected in male brains. (**C**) When immunity induction is restricted to the BBB using *nrv2-Gal80*, reduced infiltration numbers in both sexes while male brains still show higher infiltration. (**D**) When immunity induction blocked in the perineural glia (PG) with *Tret1-Gal80* strongly reduced infiltration in both sexes while males show significantly higher infiltration. (**E**) When immunity induction is active in all glial cells but the subperineurial glia (SPG)using *moody-Gal80*, macrophage infiltration is greatly reduced in both sexes and no sex difference is detected. n = 6-15, statistics: Mann-Whitney with p-values of * ≤ 0.05; **≤ 0.01; *** ≤ 0.001, **** ≤ 0.0001. PG: perineurial glia; SPG: subperineurial glia; NL: neural lamella; N: neuron; CG: cortex glia; ALG: astrocyte-like glia; EG: ensheathing glia, BBB: Blood-brain barrier.

When we expressed *PGRP-LE* in all glial cells but the *nrv2* positive glia, we still detected a higher invasion rate in males albeit the general invasion rate appears slightly reduced (**Figure 3B,C**). When *PGRP-LE* was expressed in all glial cells but the *tret1* positive perineurial glia, invasion rates were further reduced, but a preferred invasion into the male brain was still be detected (**Figure 3B,D**). However, when we expressed *PGRP-LE* in all glial cells but the *moody* positive glia, no difference in invasion rates between males and females was observed (**Figure 3B,E**). Thus, we can conclude that the subperineurial glial cells are crucial for the sex-specific invasion of macrophages upon immunity induction.

### Genetic screen for genes controlling sex-specific invasion rates

To address how sex-specific differences might arise in the subperineurial glia, we first reasoned that differences in gene expression would account for the observed invasion preference into male brains. Recently, a transcriptomic analysis was conducted for male and female subperineurial glial cells and resulted in a list of 284 transcripts that showed pronounced sex-specific differences in their expression (Lama et al., 2022). We screened this list for those candidates that, according to scRNA seq data (Davie et al., 2018), show clear expression in the adult BBB and compiled a list of 35 genes (**Table S1**). These genes were subsequently silenced in a pan-glial manner via RNA interference in the background of immunity induction (see Materials and Methods for details). Based on the results obtained, we selected further 53 Drosophila genes, which were also analyzed in the background of immunity induction (**Table S1**).

To control for phenotypic variability that for example might be induced by the activation of the RNA interference mechanism, we first performed a number of control experiments and silenced Drosophila genes not expressed in glial cells (*para*, *ppk26*, *TrpA1*) or non-Drosophila genes (*lacZ*, *LexA*, *luciferase*). For all genotypes, 18-24 h APF old pupal brains of up to 9 animals of either sex were analyzed (see Materials and Methods for a description of the analysis pipeline). Although we noted considerable differences in the number of infiltrated macrophages among all these control genotypes, the ratio of the number of macrophages invaded in the male versus the female brain stayed above 1,8 and in the case of silencing luciferase was more than 12-fold (**Figure S1**).

In a next step, we sorted all analyzed genotypes according to the invasion ratio and at the same time indicated the mean numbers of macrophages invaded in the two sexes (**Figure 4**). Genes that were overexpressed are labelled with OE in front of the name (**Figure 4**). Expression of 12 gene silencing constructs resulted in a highly sexually dimorphic infiltration of macrophages. In these genotypes invasion into the female brain appears rather efficiently blocked while invasion of the male brain is not affected (high sex diff.). Expression of 23 constructs suppressed the male-specific invasion bias to a level that no sex-specific differences could be detected anymore (rescued sex diff.). Expression of 12 further constructs increased macrophage invasion rates into the female brain but not into the male brain and thus reversed the original sex-bias (reversed sex diff.). The remaining transgenes analyzed did not result in changes of the sex specific invasion rates (control range).

**Figure 4:**
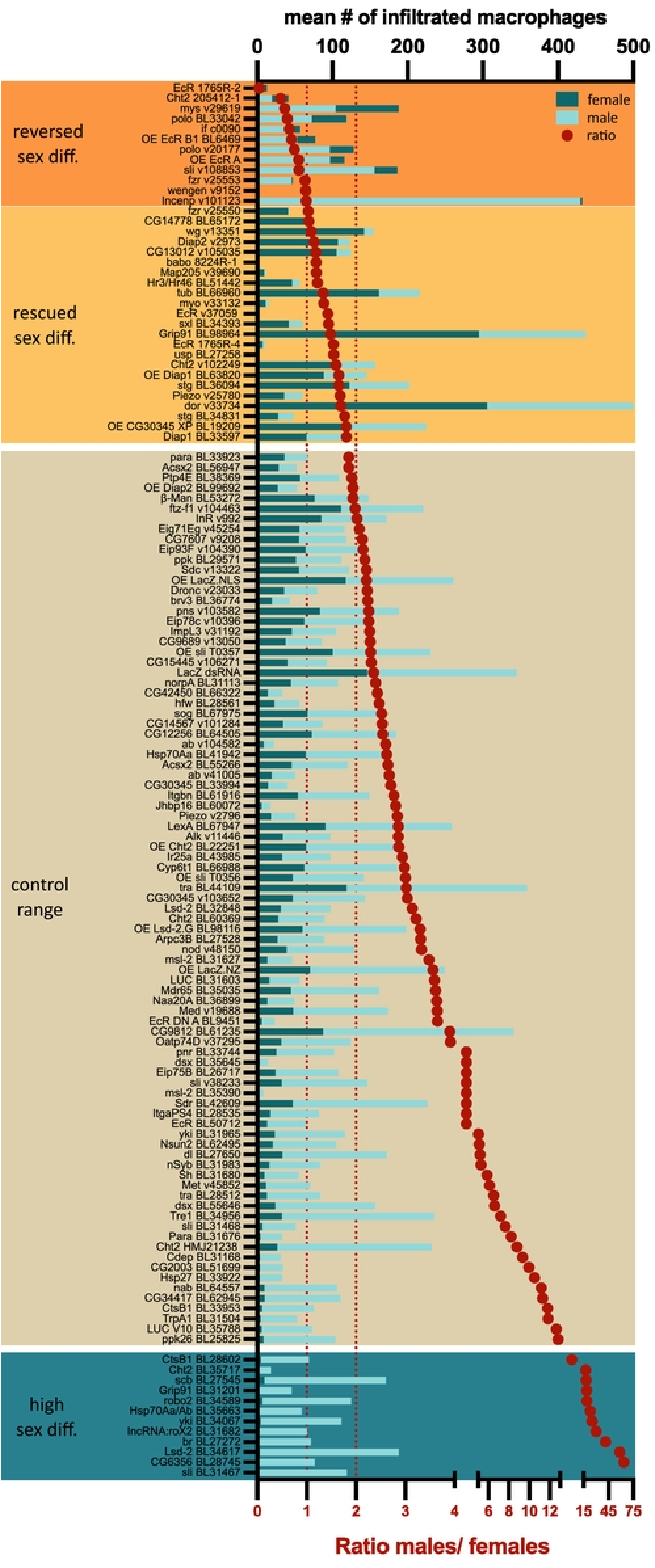
Genetic analysis of macrophage infiltration. Mean infiltration numbers of macrophages into male and female brains of 17-24 h APF upon immunity induction and concomitant pan-glial expression of either dsRNA constructs or overexpression constructs. Red dots indicate the ratio of infiltration into male and female brains. For exact values see Table S1. The genotypes are sorted by the ratio. Four regions are defined: control range, reversed sex difference, rescued sex difference and high sex difference. For n see Table S1.

### Analysis of candidate genes suggest an interaction of perineurial glia and neural lamella for sex-specific macrophage invasion

According to the initial microarray data, *Chitinase 2* (*Cht2*) expression is most highly dimorphic with about 30 times higher expression in female brains (Lama et al., 2022). In the adult, *Cht2* expression is mostly found in the perineurial glia that closely interact with the subperineurial glia (Davie et al., 2018). *Cht2* encodes a member of the glycosyl hydrolase 18 family that is implicated in chitinous ECM biosynthesis (Pesch et al., 2016, 2017).

Silencing of *Cht2* was conducted with four different transgenes (**Figure 5A**). Expression of one of these transgenes (*UAS-Cht2^dsRNA_205412-1^*) reverted the sex ratio and more macrophages invaded the female brain compared to the male brain. Pan-glial silencing of *Cht2* using *UAS-Cht2^dsRNA_v102249^* resulted in a rescued sex difference. However, expression of two additional transgenes (*UAS-Cht2^dsRNA_BL60369^*, *UAS-Cht2^dsRNA_HMJ21238^*) did not affect the sex ratio (**Figure 5A,B**). To complement the loss of function analysis we induced *Cht2* overexpression using the *P[Mae-UAS.6.11]* element that carries a UAS-element at its 5’ end. The insertion of *P[Mae-UAS.6.11]* is upstream of the *Cht2RA* and *Cht2RC* transcriptional start sites (FlyBase) and should thus allow Gal4-dependent overexpression. However, pan-glial expression of *Cht2* did not affect macrophage invasion (**Figure 5C**).

**Figure 5:**
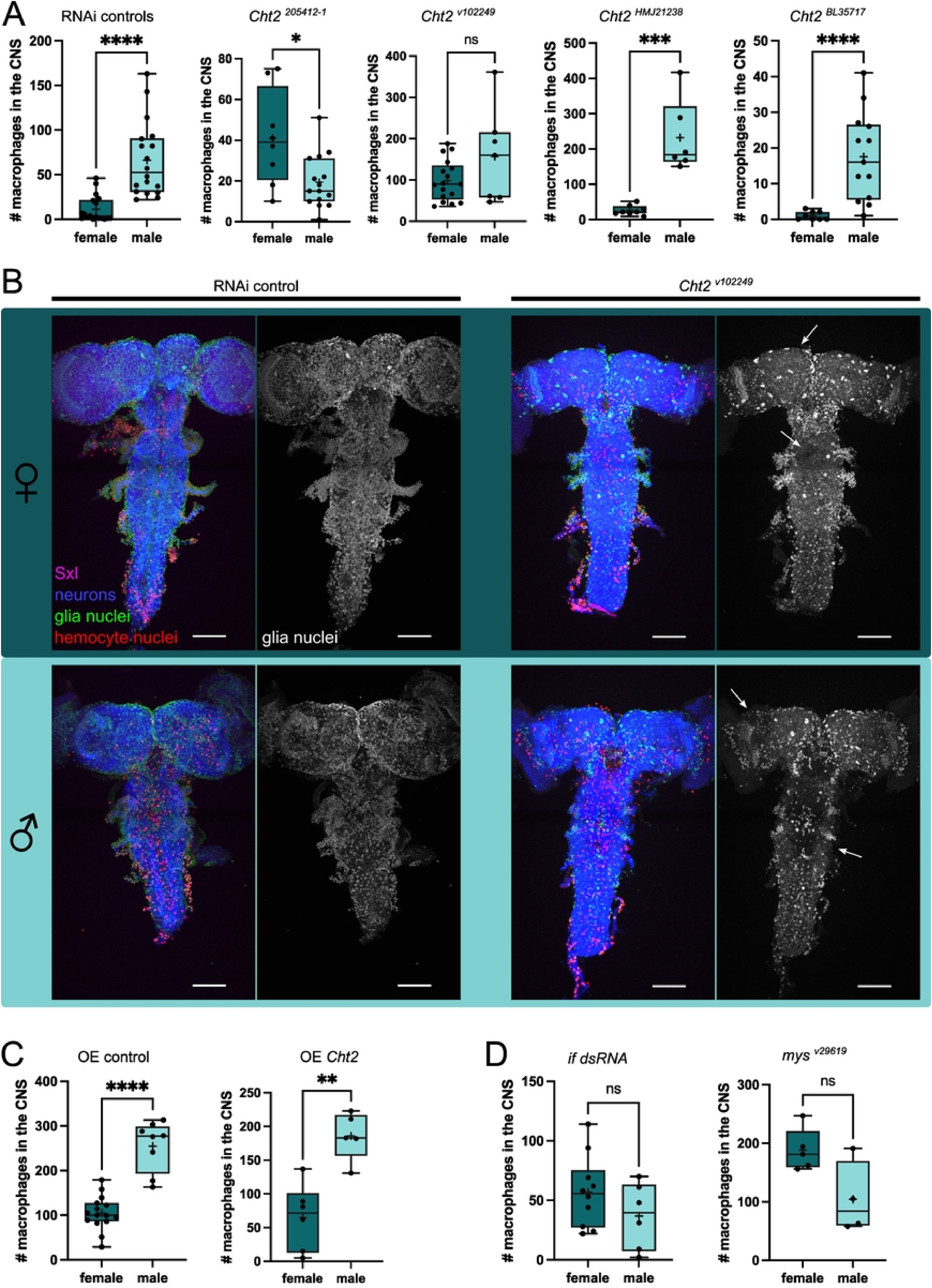
The neural lamella likely contributes to sexually dimorphic macrophage infiltration. (**A**) Quantification of macrophages infiltration into 17-24 h APF old pupal brains upon immunity induction and concomitant pan-glial downregulation of *Cht2*. Macrophages were labeled via *srpHemo-H2A-3xmCherry*. Four different dsRNA expressing constructs were used: *(UAS-Cht2^dsRNA_205412-1^; UAS-Cht2^dsRNA_VDRC102249^; UAS-Cht2^dsRNA_HMJ21238^; UAS-Cht2^dsRNA_BL35717^).* (**B**) Representative confocal maximum intensity projections of pupal CNS with immunity induction. RNAi control (*UAS-Luciferase^V10_BL35788^* and *UAS-Luciferase^dsRNA_BL31603^* combined), *Cht2* was silenced using *UAS-Cht2^dsRNA_VDRC102249^*. Glial cells were labeled with anti-Repo antibody (green, grey). Expression of the female specific protein Sxl (magenta) is used to determine the sex of the specimen. Neuronal membranes are in blue (anti-HRP) and macrophage nuclei are in red (anti-dsRed). Knockdown of *Cht2* led to an abnormal and disorganized morphology with reduced numbers of glial cells in males and females (arrows). Scale bars 100 µm. (**C**) Overexpression of *Cht2* using the insertion *Mae^BL22251^* did not change the infiltration sex difference. (**D**) Quantification of macrophage infiltration into 17-24 h APF old brains upon immunity induction and concomitant pan-glial downregulation of *if* (*UAS-if ^dsRNA_VDRC44885^*) and *mys* (*UAS-mys ^dsRNA_VDRC29619^*) rescues or reverses infiltration difference between males and females. For n see Table S1, statistics: Mann-Whitney with p-values of * ≤ 0.05; **≤ 0.01; *** ≤ 0.001, **** ≤ 0.0001.

The above knockdown data suggested a possible contribution of the neural lamella covering the entire nervous system which has been implicated earlier in macrophage invasion (Winkler et al., 2025). Thus, we tested whether integrins, which link the glial blood-brain barrier to the neural lamella (Meyer et al., 2014; Xie & Auld, 2011), might affect sex-specific macrophage invasion, too. Upon pan-glial knockdown of either *inflated (if)* or *myospheroid (mys)*, which encode the α- and β-integrin subunits, respectively, the sex difference in macrophage invasion was removed, with equally strong infiltration found in both male and female brains. (**Figure 5D**).

### Perineurial glia cell number affects sex-specific macrophage invasion

The perineurial glia which abut the neural lamella, interact with the subperineurial glia (Contreras et al., 2026) and thus might be important to establish a sex difference in these cells. The perineurial glial cells are the only mitotically active cell type of the blood-brain barrier and divide during pupal stages (Awasaki et al., 2008). Thus, we were intrigued by the finding that *cdc25* / *string* (*stg*) shows sexually dimorphic expression in the perineurial glia (Davie et al., 2018; Lama et al., 2022). *stg* encodes a tyrosine protein phosphatase required for progression of the cell cycle and in *stg* mutants no mitotic divisions occur (Edgar & O’Farrell, 1989).

Pan-glial silencing of *stg* using two different transgenes (*UAS-stg^dsRNA_BL36094^* and *UAS-stg^dsRNA_34831^*) resulted in a significant but mild rescue of the sex difference during macrophage invasion (**Figure 6A,B, Figure S1)**. The String protein physically interacts with Polo that is also required for cell cycle progression (Kachaner et al., 2017). To further test, whether the control of glial cell cycle might contribute to sex-specific macrophage invasion into the brain, we silenced *polo* using two independent RNAi constructs. Interestingly, in the absence of *polo* function, many more macrophages invaded the female brain leading to a reversion of the invasion preference (**Figure 6A,C, Figure S1**).

**Figure 6:**
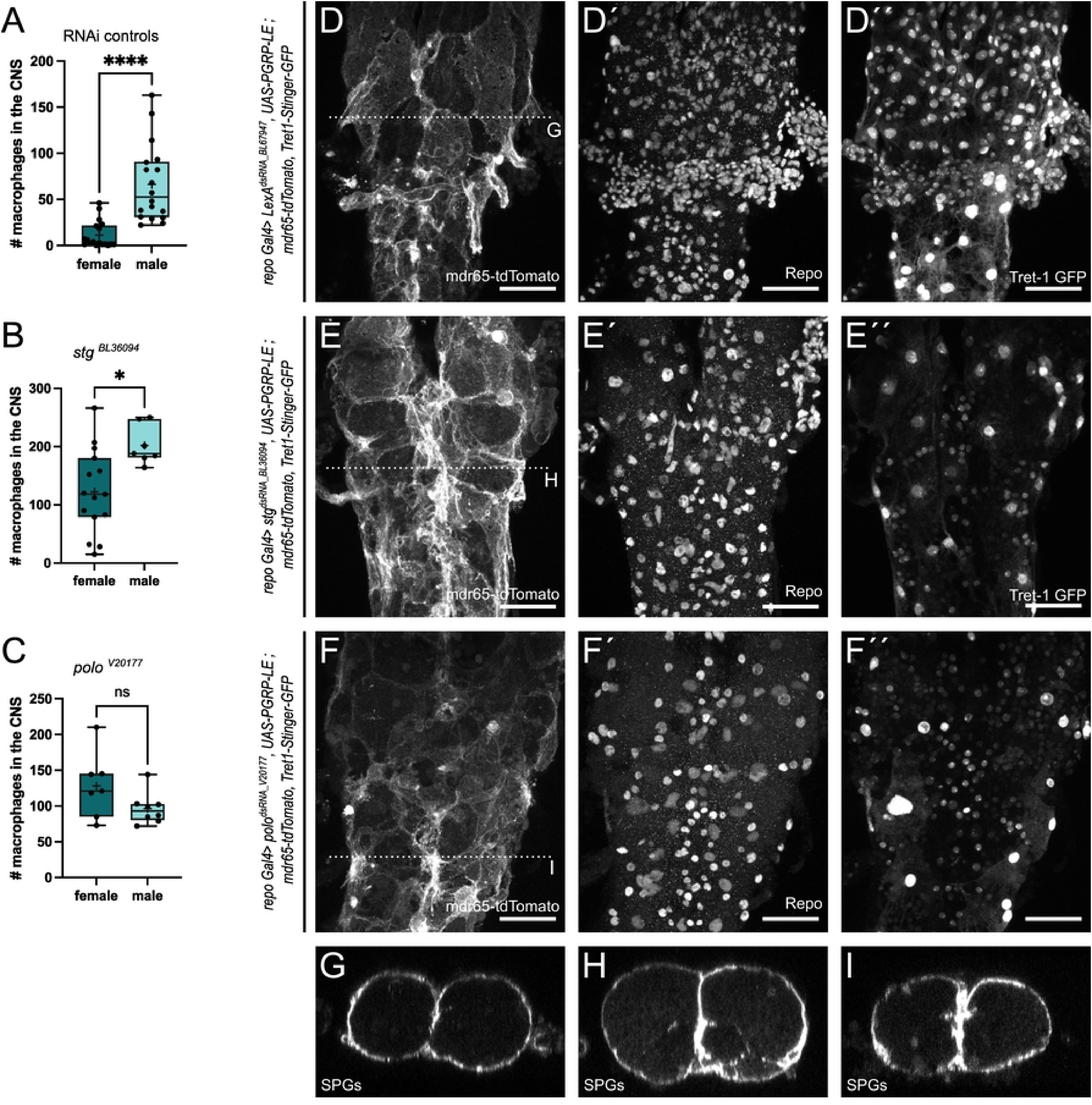
Perineurial glia proliferation affects macrophage infiltration. (**A-C**) Quantification of macrophage infiltration into 17-24 h APF old brain upon immunity induction. (**A**) RNAi control (*UAS-Luciferase^V10_BL35788^* and *UAS-Luciferase^dsRNA_BL31603^* combined). (**B**) Concomitant pan-glial silencing of *stg* (*UAS-stg^dsRNA_BL6094^*) reduced the infiltration sex difference. (**C**) Silencing of *polo* (*UAS-polo^dsRNA_V20177^*) rescued the sex difference. Macrophages were labeled via *srpHemo-H2A-3xmCherry*. For n see Table S1, statistics: Mann-Whitney with p-values of * ≤ 0.05; **≤ 0.01; *** ≤ 0.001, **** ≤ 0.0001. (**D-D′′**) Blood-brain barrier of 17-24 h APF female pupal brains from control animals upon immunity induction. Glial cells are labeled by Repo expression, SPGs were labeled with *mdr65-tdTomato,* PGs were labeled using *Tret1-Stinger-GFP*. Representative maximum intensity projections of VNC surfaces are shown. The dashed line indicates the position of the orthogonal section shown in (G). SPGs fully engulf the entire VNC. (**E-E′′**) As in (D-D′′) but with concomitant pan-glial *stg* (*UAS-stg^dsRNA_BL36094^*) knockdown. The dashed line indicates the position of the orthogonal section shown in (H). SPGs fully engulf the entire VNC. *stg* knockdown reduces the number of glial cells. (**F-F′′**) As in (D-D′′) but concomitant pan-glial *polo* knockdown (*UAS-polo^dsRNA_V20177^*) animals. *polo* knockdown also reduces the glial cell numbers. The dashed line indicates the position of the orthogonal section shown in (I). SPGs fully engulf the entire VNC. n = ≥ 3. Scale bars 50 µm.

To follow the development of the perineurial glia we utilized a *Tret1-stingerGFP* fusion construct (Hertenstein et al., 2021), and concomitantly tested the integrity of the subperineurial glia using a *mdr65-tdTomato* fusion construct (Benmimoun et al., 2020). Indeed, upon pan-glial silencing of *stg* reduced numbers of perineurial glial cells were noted in pupal brains (**Figure 6D,E**). Interestingly, the abdominal perineurial glial cells were less affected while the numbers of perineurial glial cells of thoracic neuromers or of the brain lobes are severely reduced. Somewhat more pronounced results were found upon silencing of *polo* (**Figure 6F**). In both cases the subperineurial glia that forms the actual occluding blood-brain barrier appeared intact and well established (**Figure 6G-I**). Notably, upon immunity induction male pupal brains seem to have less glial cells compared to female brains. This dimorphism was reduced or rescued in many experimental conditions with rescued infiltration differences including *stg* and *polo* knockdowns (**Figure S2**).

Together these findings support the notion that proliferating perineurial glial cells are relevant for sex-specific invasion of macrophages into the pupal CNS and therefore likely influence the sex-specific differences in the subperineurial glia.

### Ecdysone signaling controls sex-specific properties of the blood-brain barrier

During development, cell proliferation is modulated by the steroid hormone ecdysone (Yamanaka et al., 2013). Depending on its concentration, ecdysone can affect proliferation in either a positive or negative manner (Oliveira & Homem, 2023; Perez-Mockus et al., 2023). Since in this context ecdysone signaling is also able to interact with *stg* (Guo et al., 2016), we decided to silence expression of the *Ecdysone receptor* (*EcR*) in a pan-glial manner. This knockdown resulted in dramatically reduced invasion rates of macrophages into the brain (**Figure 7A,B**). Importantly, no preferred invasion preference was detected for the male CNS. The use of a second dsRNA construct (NIG-fly_1765R-4) resulted in a similar loss of a preferred invasion of macrophages into the male brain (**Figure 7C**). A third dsRNA construct (BL50712), however, only mildly affected the invasion rate (**Figure 7D**).

**Figure 7:**
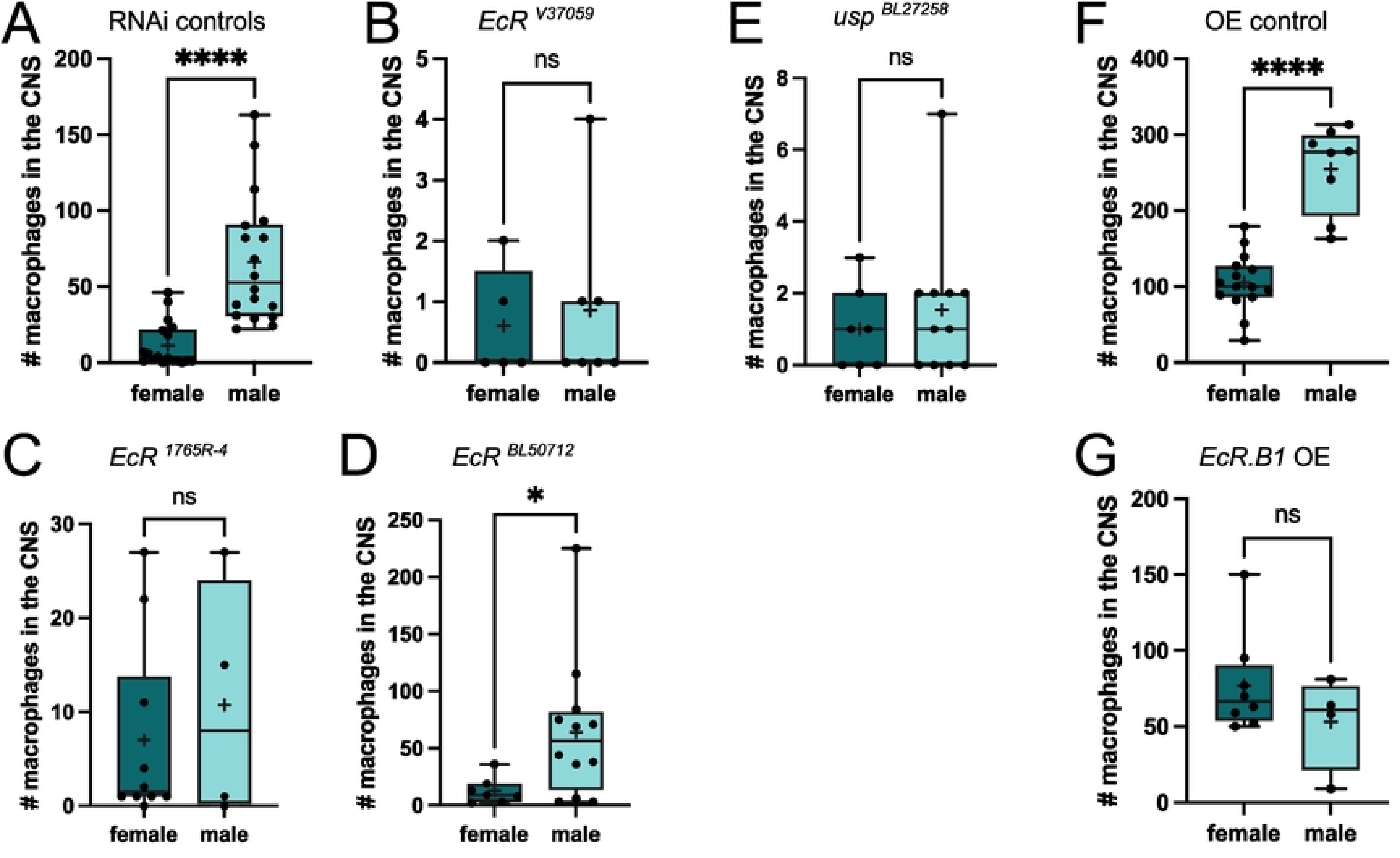
*EcR* and *usp* affect sex-specific macrophage invasion. (**A**) Quantification of macrophage infiltration into the brains of 17-24 h APF animals upon immunity induction. (**B,C**) Upon concomitant pan-glial downregulation of *EcR* using two RNAi constructs (*UAS-EcR^dsRNA_v37059^, UAS-EcR^dsRNA_1765R-4^*) no sex-specific difference in macrophage infiltration is noted (**D**) However, knockdown of *EcR* with the third RNAi *UAS-EcR^dsRNA_BL50712^* did not lead to complete rescue of the sex difference. (**E**) Silencing of *usp* (*UAS-usp^dsRNA_BL27258^*) inhibits infiltration in both sexes and rescues the infiltration sex difference. (**F,G**) Overexpression of *EcR* Isoform increases infiltration rates into the female brain and rescues the sex-specific infiltration differences. For n see Table S1, statistics: Mann-Whitney with p-values of * ≤ 0.05; **≤ 0.01; *** ≤ 0.001, **** ≤ 0.0001.

To further test the hypothesis that EcR signaling influences sex-specific rates of macrophage invasion into the brain, we analyzed Ultraspiracle (Usp), which forms obligate heterodimers with EcR (Yao et al., 1993). In support of the notion that ecdysone signaling participates in the regulation of sex-specific macrophage invasion into the brain, knockdown of *usp* also alleviated the sex-specific differences in the invasion rate (**Figure 7E**). To further test the involvement of ecdysone signaling in macrophage invasion, we overexpressed the different EcR isoforms concomitantly with *PGRP-LE* in all glial cells. Similar as *EcR* knockdown, *EcR* overexpression alleviates the sex-specific difference in the number of invaded macrophages into the CNS. However, in contrast to *EcR* knockdown, lower numbers of invaded macrophages are observed only in the male brain upon pan-glial *EcR* overexpression (**Figure 7F,G**). Thus, we conclude that ecdysone signaling is active in glial cells in a sex-specific manner to allow entry of macrophages into the CNS.

### The Ecdysone receptor is expressed by the blood-brain barrier glia

Three different protein isoforms are generated by the *ecdysone receptor* gene (*EcR-A, EcR-B1, EcR-B2*). In a next step we determined the localization of EcR-A and EcR-B1 in glial cells by specific monoclonal antibodies (EcR-A: 15G1a, EcR-B1: AD4.4; DSHB, University of Iowa). Both isoforms are expressed in the larval CNS, however, EcR-A at very weak levels. Only few glial cells express *EcR-A* and little expression of *EcR-A* can be detected at the blood-brain barrier. In contrast, *EcR-B1* is prominently expressed in the larval and also pupal brains. Here, expression is noted in many but not all neurons (**Figure 8A,B**). In addition, EcR-B1 localizes in Repo positive glial cells located at the outer surface, while it cannot easily be detected within glial cells of the CNS cortex (**Figure 8A,B**). Upon pan-glial *EcR* silencing, *EcR* expression in glia is lost, while expression in CNS neurons persists (**Figure 8C**). Thus, the dsRNA construct is effective.

**Figure 8:**
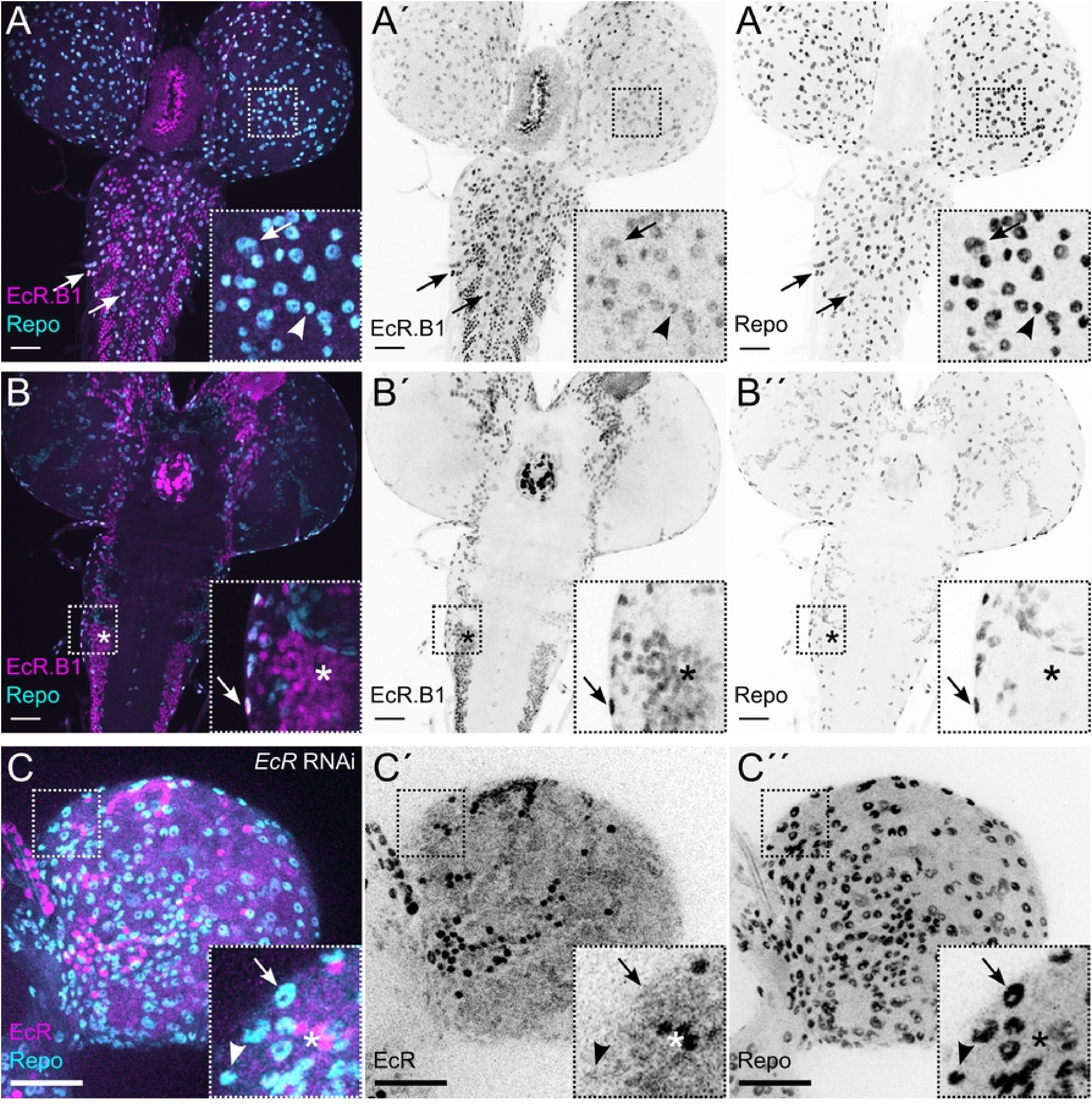
EcR-B1 is expressed in surface glial cells. (**A-A´´**) Maximum intensity projection of the CNS surface of wandering L3 Canton-S larvae stained for EcR-B1 (magenta) and Repo (cyan). EcR-B1 localizes in nuclei of SPGs (arrows) and PGs (arrowheads). **(B)** Medial section of the same stack as in (A). EcR-B1 is also strongly expressed in neuronal subsets (asterisks). (**C**) Knockdown of *EcR* (*UAS-EcR^dsRNA_1765R-4^*) reduces EcR expression in surface glial cells (arrows, arrowheads) of wandering L3 larvae while its expression in neuronal nuclei (asterisks) remains detectable. n = 3. Scale bars 50 µm.

### Activation of Ecdysone signaling at the blood-brain barrier

During metamorphosis, the expression of the ecdysone receptor *EcR-B1* in the developing mushroom bodies is targeted by TGF-β signaling (Zheng et al., 2003). Here, glial cells secrete the TGF-β ligand Myoglianin (Myo), which activates Baboon (Babo), a type I receptor for activin-like ligands. Baboon can use either Punt or Wit as a type II receptor. Interestingly, all of these receptors are expressed by the blood–brain barrier (Awasaki et al., 2011; Davie et al., 2018).

We first tested whether the expression of the ecdysone receptor *EcR-B1* in the blood-brain barrier is indeed regulated by TGF-β signaling. For this we silenced either *babo* and *myo* expression in a pan-glial manner in otherwise normal animals and determined the localization of the EcR in the blood-brain barrier. To quantify possible changes in expression levels we determined the fluorescence intensity of 30 peripheral glial nuclei at a position of the blood-brain barrier (**Figure 9A,B**). In male brains we noted a higher but statistically not significant increased EcR expression. Interestingly, while *myo* knockdown has a strong effect on *EcR* expression in the male brain it does not affect *EcR* expression in the female brain while knockdown of *babo* equally affects both sexes (**Figure 9A,B**). Thus, TGF-β signaling appears to promote *EcR* expression in a sex-specific manner (**Figure 9A,B**).

**Figure 9:**
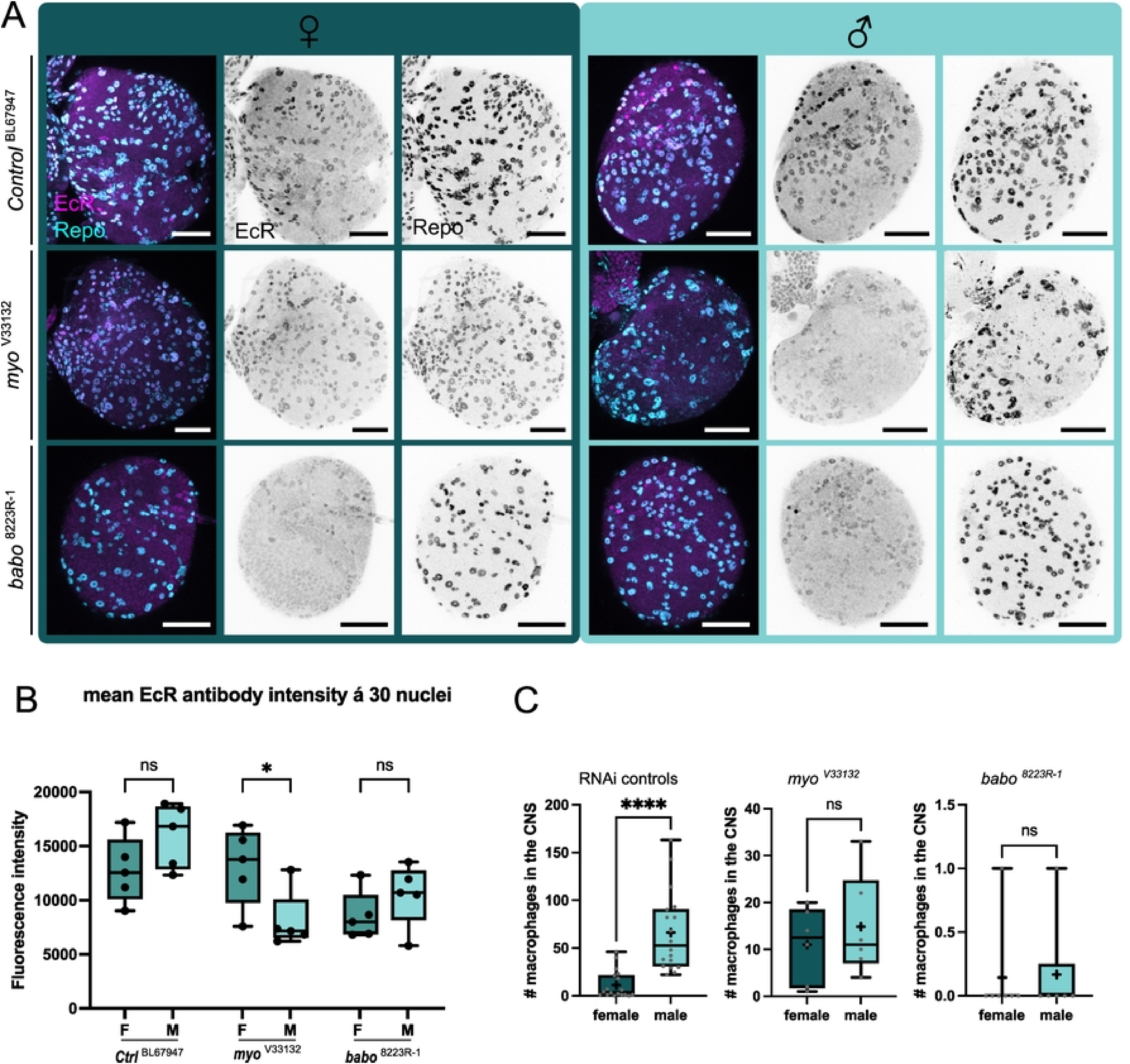
TGF-β signaling is involved in infiltration differences potentially via sexually dimorphic expression control of EcR. (**A**) Representative confocal images of larval (L3) optic lobe surfaces stained for EcR localization (magenta, grey), glial nuclei are in cyan, grey. Female brains are shown on the left, male brains are shown on the right. Top row: Upon pan-glial driven expression of a control dsRNA element (*LexA*^dsRNA_BL67947^) EcR localization is not affected in both female and male brains. Middle row: Upon pan-glial silencing of *myoglianin* (*myo*^dsRNA_VDRC33132^) EcR localization is mostly affected in male glia. Bottom row: Upon pan-glial silencing of *baboon* (*babo*^dsRNA_8224R-1^) glial EcR localization is affected in female and male brains. n = 5. (**B**) Quantifications of the mean EcR signal of 30 surface glia nuclei. n = 5. p-values are: * ≤ 0.05; **≤ 0.01; *** ≤ 0.001, **** ≤ 0.0001. (**C**) Quantification of macrophage infiltration of brains of 17-24 h APF animals upon immunity induction and concomitant pan-glial downregulation of *myo* (*UAS-myo^dsRNA_v33132^*) or *baboon* (*UAS-babo^dsRNA_822R-1^*). Both conditions rescue the infiltration difference between males and females. For n see Table S1, statistics: Mann-Whitney with p-values of * ≤ 0.05; **≤ 0.01; *** ≤ 0.001, **** ≤ 0.0001. Scale bars 50 µm.

Next, we silenced *myo* as well as *babo* expression via RNA-interference in the immunity induction model and determined the number of invading macrophages. Upon pan-glial knockdown of either *myo* or *babo*, macrophage invasion into the pupal brain was drastically reduced (**Figure 9C**). Interestingly, any sex-specific bias for male brain infiltration was removed.

## Discussion

Here, we report on the mechanisms that contribute to the sexual dimorphism of the Drosophila blood-brain barrier, a key contributor to sex-specific immune privilege in a neuroinflammation model. The Drosophila blood-brain barrier comprises two glial cell types: Perineurial glial cells are situated below the dense extracellular matrix called neural lamella and contact the hemolymph, the blood equivalent of insects. Below the perineurial glia are the subperineurial glial cells that form occluding septate junctions. These two cell types control macrophage invasion in a sexually dimorphic manner.

Macrophages are patrolling immune cells located in the Drosophila hemolymph. They normally never enter the nervous system. However, upon overexpression of metalloproteases Mmp1 or Mmp2 which are needed for remodeling of the neural lamella, macrophages can be detected in a healthy fly brain (Winkler et al., 2025). This suggests that entry to the nervous system can be regulated by modulation of the ECM, which is also sensitive to systemic signals (Gera et al., 2022; Kim et al., 2021). Here we have induced blood-brain barrier permeability by pan-glial overexpression of *PGRP-LE* which activates the IMD pathway (Winkler et al., 2021). Thus, permeability of the blood-brain barrier might also be regulated by brain specific signals. Sex-specific invasion of macrophages is therefore regulated by an interplay of systemic and intrinsic signals.

Interestingly, we noted a sex-specific invasion of macrophages into the brain with higher infiltration numbers in male pupae within the first 12 h after puparium formation (APF). This sex-specific infiltration difference is due to the glial cells constituting the blood-brain barrier. We do not favor the idea that differences in the number of macrophages can explain higher infiltration into the male brain. Normally macrophage number scales with size of the animal and females are generally larger than males (Kleinhesselink et al., 2011). Moreover, we failed to detect any difference in macrophage number between sexes at the onset of macrophage invasion. Possibly, sex differences in infiltration rates may originate from the glial cells that execute the PGRP-LE driven immunity induction. Previously it has been reported that a sexual dimorphism exists in immune pathway regulation upon infection (Dähn & Wagner, 2025; Peng et al., 2025). However, as no differences in PGRP-LE expression was initially found in female and male brains, the initial activation of the IMD pathway appears equal in males and females. Thus, other glia-intrinsic factors must exist to explain the sex-specific macrophage invasion. This is supported by the finding that manipulation of Drosophila sex determination components altered the infiltration bias. Sex-specific differences are in particular relevant in the glial cells constituting the blood-brain barrier that provides a stronger protection in females compared to males. Sex-specific differences in the blood-brain barrier have been noted earlier in Drosophila where male-specific factors are required for male courtship behavior (Hoxha et al., 2013).

Similarly, sex-specific differences are likely to exist in the mammalian blood-brain barrier. In humans, a dysfunctional blood-brain barrier is a hallmark of neurodegenerative diseases and neuroinflammation. Under such inflammatory conditions, cytokines such as IL-1β, IL-6, or growth factors such as VEGF or TGF-β are released (Chen et al., 2024; Grammas, 2011; Gryka-Marton et al., 2025) and trigger opening of the blood-brain barrier. This allows extravasation of immune cells into the brain (Engelhardt et al., 2016; Sweeney et al., 2018) (Z. Zhao et al., 2015; Zlokovic, 2011). Importantly, human neurodegenerative diseases show a strong sex bias with for example multiple sclerosis being 3 times more prevalent in women than in men. However, both healthy women and those with neurological disorders often have a greater structural integrity of the blood-brain barrier than men (Panou & Privitera, 2026; Parrado-Fernández et al., 2018). Likewise, a sexually dimorphic blood-brain barrier appears to exist in mice. Male mice have a softer brain ECM than females, owing to differences in ECM composition and, likely, integrin expression (Batzdorf et al., 2022; DeCasien et al., 2026; Nkansah et al., 2025). This may contribute to sex-specific macrophage invasion, since migrating cells prefer stiffer substrates (Kang et al., 2024; Lo et al., 2000). In addition, hormones might regulate macrophage extravasation as estradiol protects mice from experimental autoimmune encephalomyelitis (EAE) (Seifert et al., 2017). Hormones can influence BBB properties in various ways. Estrogen is considered to have neuroprotective functions and female mice after ovariectomy show increased BBB permeability, which could be ameliorated by estrogen treatment (Cipolla et al., 2009; Dion-Albert et al., 2022; Wilson et al., 2008). Possibly, this effect is mediated by integrins that are upregulated in response to estradiol in endothelial cells (Cid et al., 1999; Piehl et al., 2026).

In order to identify mechanisms underlying the establishment of sex-specific barrier properties we utilized the power of Drosophila genetics. Starting from expression data we analyzed the contribution of several genes to increased invasion into an inflamed male brain. Our genetic screen uncovered two mechanistic avenues that participate in the formation of a sexually dimorphic blood-brain barrier during neuroinflammation. One utilizes systemic signals that influence barrier properties of the subperineurial glial cells such as ecdysone. The other set of genes exemplifies brain-derived signals such as TGF-β like ligands to activate EcR activity in the blood-brain barrier.

The Drosophila steroid hormone ecdysone is known for its influence on molting but has additional functions during the establishment of cell polarity (DaCrema et al., 2021; Romani et al., 2009). Here we show that ecdysone receptor together with its binding partner Ultraspiracle (Usp) acts in the blood-brain barrier and its function contributes to a sexually dimorphic blood-brain barrier. Possibly, EcR might also affect cell polarity in the subperineurial glia similar to its function in imaginal disc cells. The import of ecdysone into the CNS requires the ecdysone importer Oatp74D in the BBB (Okamoto et al., 2018; Okamoto & Yamanaka, 2020). However, knockdown of *Oatp74D*, as well as of *mdr65*, which is involved in ecdysone export, did not alter macrophage infiltration rates upon immunity induction (see Figure 4, Table S1), which indicates that either ecdysone does not rely on import via Oatp74D, or that EcR functions independently of ecdysone in the context of immunity induction.

How does EcR control a sex-specific opening of the blood brain barrier? In our genetic screen we uncovered several candidates that affected the proliferation of the perineurial glial cells and rescued the sex difference in macrophage invasion. Thus, we anticipate that this cell type emits additional signals needed for barrier formation of the subperineurial glia. Perineurial glial cells are born during embryonic stages and - depending on receptor tyrosine kinase signaling - proliferate until pupal stages (Avet-Rochex et al., 2012; Awasaki et al., 2008; Franzdóttir et al., 2009; Kremer et al., 2017; Matzat et al., 2015; Silies et al., 2007; Stork et al., 2008). We have recently shown that loss of perineurial glia severely affects the polarity of the subperineurial glia and disrupts the formation of septate junctions (Contreras et al., 2026). This might explain their influence of sexually dimorphic barrier in the immunity model.

Other, hemolymph born signals, might also affect remodeling of the neural lamella, which is important during macrophage invasion (Winkler et al., 2025). Interestingly, the gene *Cht2*, that is strongly expressed by perineurial glia in female brains, encodes an enzyme that is linked to ECM remodeling in the fly cuticle. In vertebrates, chitinases and chitinase-like proteins are produced by astrocytes and microglia and are considered potential biomarkers for neurological disorders (Pinteac et al., 2021). These proteins have been implicated in several processes with the potential to generate sexually dimorphic immune cell infiltration (as discussed in Pinteac et al., 2021; Yeo et al., 2019; Yu et al., 2024; T. Zhao et al., 2020). Further studies on Cht2 as well as on related chitinase-like proteins might therefore be of relevance.

## Acknowledgements

We are indebted to S. Schirmeier, and D. Siekhaus for sharing reagents. We thank members of the Klämbt lab for critical reading of the manuscript and help throughout the project. This work was supported by a grant of the German research foundation to C.K. (Kl588/32).

## Materials and Methods

### Fly work

Flies were maintained under standard laboratory conditions at 25 °C, unless otherwise specified. The fly strains used in this study, including their respective sources, are listed in Table 1.

**Table 1.**

| **Genotype** | **Origin / Identifier** |
|---|---|
| Driver lines |  |
| *w[1118]; P{w[+m\*]=GAL4}repo/TM3, Sb[1]* | BL7415 |
| Other |  |
| *Sp/CyO; srpHemo-H2A-3xmCherry* | (Gyoergy et al., 2018) |
| *Sp/CyO; srpHemo-moe-3xmCherry* | (Gyoergy et al., 2018) |
| *mdr65-tdTomato* | (Benmimoun et al., 2020) |
| *Tret1-Stinger GFP* | (Hertenstein et al., 2021) |
| *Canton-S* | BL64349 |
| Protein expression lines |  |
| *w\*; UAS-PGRP-LE.FLAG* | BL33054 |
| *w[1118]; P{w[+mC]=UAS-lacZ.NZ}J312* | BL3956 |
| *w<sup>+</sup>; UAS-LacZ NLS / II* | BL4410 |
| Gal80 lines |  |
| *w<sup>+</sup>;; nrv2-Gal80/ III* | (Winkler et al., 2021) |
| *w<sup>+</sup>;; Tret1-Gal80/ III* | Gift from S. Schirmeier |
| *w<sup>+</sup>;; Moody-Gal80/ III* | (Benmimoun et al., 2020) |
| fly lines used for screening |  |
| *w1118; P{GD4062}v41005* | VDRC 41005 |
| *w1118; P{KK110195}VIE-260B* | VDRC 104582 |
| *w1118 P{GD42}v11446* | VDRC 11446 |
| *y[1] v[1]; P{y[+t7.7] v[+t1.8]=TRiP.JF02679}attP2* | BL27528 |
| *y[1] sc[\*] v[1] sev[21]; P{y[+t7.7] v[+t1.8]=TRiP.HMC03953}attP40* | BL55266 |
| *y[1] sc[\*] v[1] sev[21]; P{y[+t7.7] v[+t1.8]=TRiP.HMC04387}attP2* | BL56947 |
| *y[1] v[1]; P{y[+t7.7] v[+t1.8]=TRiP.JF02303}attP2* | BL26741 |
| *P{NIG.8224R}1* | 8224R-1 |
| *y[1] v[1]; P{y[+t7.7] v[+t1.8]=TRiP.JF02585}attP2* | BL27272 |
| *y[1] v[1]; P{y[+t7.7] v[+t1.8]=TRiP.JF02462}attP2* | BL33763 |
| *y[1] v[1]; P{y[+t7.7] v[+t1.8]=TRiP.JF02389}attP2* | BL36774 |
| *y[1] v[1]; P{y[+t7.7] v[+t1.8]=TRiP.HMC03488}attP40* | BL53272 |
| y[1] v[1]; P{y[+t7.7] v[+t1.8]=TRiP.JF01661}attP2 | BL31168 |
| *y[1] sc[\*] v[1] sev[21]; P{y[+t7.7] v[+t1.8]=TRiP.HMS00155}attP2* | BL34838 |
| *y[1] sc[\*] v[1] sev[21]; P{y[+t7.7] v[+t1.8]=TRiP.HMC05524}attP40* | BL64506 |
| *P{KK113056}VIE-260B* | VDRC 105035 |
| *P{KK105646}VIE-260B* | VDRC 101284 |
| *y[1] sc[\*] v[1] sev[21]; P{y[+t7.7] v[+t1.8]=TRiP.HMC06047}attP40* | BL65172 |
| *P{KK104296}VIE-260B* | VDRC 106271 |
| *y[1] sc[\*] v[1] sev[21]; P{y[+t7.7] v[+t1.8]=TRiP.HMC03148}attP2* | BL51699 |
| *[1] sc[\*] v[1] sev[21]; P{y[+t7.7] v[+t1.8]=TRiP.HMS00957}attP2* | BL33994 |
| *P{KK107768}VIE-260B* | VDRC 103652 |
| *w[1118]; P{w[+mC]=XP}CG30345[d04911]* | BL19209 |
| *y[1] v[1]; P{y[+t7.7] v[+t1.8]=TRiP.HMJ30022}attP40* | BL62945 |
| *y[1] v[1]; P{y[+t7.7] v[+t1.8]=TRiP.JF03173}attP2* | BL28745 |
| *w1118; P{GD3870}v9208* | VDRC 9208 |
| *w1118; P{GD3739}v13050* | VDRC 13050 |
| *y[1] v[1]; P{y[+t7.7] v[+t1.8]=TRiP.HMJ23014}attP40* | BL61235 |
| *y[1] v[1]; P{y[+t7.7] v[+t1.8]=TRiP.HMJ22549}attP40* | BL60369 |
| *P{NIG.2054R}1* | 2054R-1 |
| *y[1] sc[\*] v[1] sev[21]; P{y[+t7.7] v[+t1.8]=TRiP.GLV21082}attP2* | BL35717 |
| *P{KK111252}VIE-260B* | VDRC 102249 |
| *y1 v1; P{TRiP}attP40/CyO* | HMJ21238 (NIG) |
| *y[1] w[\*]; P{y[+t7.7]=Mae-UAS.6.11}LA00734* | BL22251 |
| *w1118; P{GD1405}v9787* | VDRC 9787 |
| *w1118; P{GD1405}v9788* | VDRC 9788 |
| *y[1] v[1]; P{y[+t7.7] v[+t1.8]=TRiP.HM05090}attP2* | BL28602 |
| *y[1] sc[\*] v[1] sev[21]; P{y[+t7.7] v[+t1.8]=TRiP.HMS00906}attP2* | BL33953 |
| *y[1] sc[\*] v[1] sev[21]; P{y[+t7.7] v[+t1.8]=TRiP.HMS05454}attP40/CyO* | BL66988 |
| *y[1] sc[\*] v[1] sev[21]; P{y[+t7.7] v[+t1.8]=TRiP.HMS00752}attP2* | BL33597 |
| *y[1] w[\*]; P{w[+mC]=UASp-Diap1.P}9-4* | BL63820 |
| *w1118; P{GD1466}v2973* | VDRC 2973 |
| *w[\*]; P{w[+mC]=UAS-Diap2.L}3* | BL99692 |
| *y[1] v[1]; P{y[+t7.7] v[+t1.8]=TRiP.JF02825}attP2* | BL27650 |
| *w1118 P{GD10124}v33734* | VDRC 33734 |
| *w1118; P{GD12376}v23033* | VDRC 23033 |
| *y[1] v[1]; P{y[+t7.7] v[+t1.8]=TRiP.HMC03114}attP2/TM3, Sb[1]* | BL50712 |
| *w1118; P{GD1428}v37059* | VDRC 37059 |
| *P{NIG.1765R}2* | 1765R-2 |
| *P{NIG.1765R}4* | 1765R-4 |
| *w[\*]; P{w[+mC]=UAS-EcR.A}3a* | BL6470 |
| *w[1118]; P{w[+mC]=UAS-EcR-B1-DeltaC655.F645A}TP1* | BL6869 |
| *w[\*]; P{w[+mC]=UAS-EcR.A.W650A}TP5* | BL9451 |
| *w[\*]; P{w[+mC]=UAS-EcR-B1}3b* | BL6469 |
| *w1118; P{GD13619}v45254* | VDRC 45254 |
| *y[1] v[1]; P{y[+t7.7] v[+t1.8]=TRiP.JF02257}attP2* | BL26717 |
| *w1118 P{GD4135}v10396* | VDRC 10396 |
| *P{KK108140}VIE-260B* | VDRC 104390 |
| *P{KK108995}VIE-260B* | VDRC 104463 |
| *w1118; P{GD9960}v25553* | VDRC 25553 |
| *w1118; P{GD9960}v25550* | VDRC 25550 |
| *y[1] v[1]; P{y[+t7.7] v[+t1.8]=TRiP.JF01719}attP2* | BL31201 |
| *y[1] v[1]; P{y[+t7.7] v[+t1.8]=TRiP.HMS06186}attP40/CyO* | BL98964 |
| *y[1] v[1]; P{y[+t7.7] v[+t1.8]=TRiP.HM05047}attP2* | BL28561 |
| *y[1] v[1]; P{y[+t7.7] v[+t1.8]=TRiP.HMC03156}attP2* | BL51442 |
| *y[1] sc[\*] v[1] sev[21]; P{y[+t7.7] v[+t1.8]=TRiP.HMS00867}attP2* | BL33922 |
| *Hsp70Aa TRiP line* | BL41942 |
| *y[1] sc[\*] v[1] sev[21]; P{y[+t7.7] v[+t1.8]=TRiP.GLV21028}attP2* | BL35663 |
| *UAS-if dsRNA/ III* | VDRC 44885 |
| *w1118; P{GD6887}v31192/TM3* | VDRC 31192 |
| *P{KK106980}VIE-260B* | VDRC 101123 |
| *w1118; P{GD104}v992* | VDRC 992 |
| *y[1] v[1]; P{y[+t7.7] v[+t1.8]=TRiP.HM05021}attP2* | BL28535 |
| *y[1] v[1]; P{y[+t7.7] v[+t1.8]=TRiP.HMJ23472}attP40* | BL61916 |
| *y[1] v[1]; P{y[+t7.7] v[+t1.8]=TRiP.HMC05065}attP40* | BL60072 |
| *yw; UAS-LacZdsRNA* | Gift from S. Schirmeier |
| *y[1] sc[\*] v[1] sev[21]; P{y[+t7.7] v[+t1.8]=TRiP.HMS05772}attP40* | BL67947 |
| *w[\*]; P{w[+mC]=UAS-Lsd-2.G}2* | BL98116 |
| *y[1] sc[\*] v[1] sev[21]; P{y[+t7.7] v[+t1.8]=TRiP.HMS01292}attP2* | BL34617 |
| *y[1] sc[\*] v[1] sev[21]; P{y[+t7.7] v[+t1.8]=TRiP.HMS00629}attP2* | BL32846 |
| *y[1] v[1]; P{y[+t7.7] v[+t1.8]=UAS-LUC.VALIUM10}attP2* | BL35788 |
| *y[1] v[1]; P{y[+t7.7] v[+t1.8]=TRiP.JF01355}attP2* | BL31603 |
| *w1118; P{GD8458}v39690* | VDRC 39690 |
| *y[1] sc[\*] v[1] sev[21]; P{y[+t7.7] v[+t1.8]=TRiP.HMS01449}attP2* | BL35035 |
| *w1118; P{GD1483}v19688* | VDRC 19688 |
| *w1118; P{GD4384}v45854* | VDRC 45854 |
| *w1118; P{GD9569}v33132* | VDRC 33132 |
| *w1118; P{GD15002}v29619* | VDRC 29619 |
| *y[1] sc[\*] v[1] sev[21]; P{y[+t7.7] v[+t1.8]=TRiP.GL01093}attP2* | BL36899 |
| *y[1] sc[\*] v[1] sev[21]; P{y[+t7.7] v[+t1.8]=TRiP.HMC05576}attP40* | BL64557 |
| *UAS-nej dsRNA / III* | (I. Schmidt et al., 2011) |
| *w1118; P{GD16725}v48150* | VDRC 48150 |
| y[1] v[1]; P{y[+t7.7] v[+t1.8]=TRiP.JF01585}attP2 | BL31113 |
| *y[1] v[1]; P{y[+t7.7] v[+t1.8]=TRiP.HMJ24019}attP40/CyO* | BL62495 |
| *y[1] v[1]; P{y[+t7.7] v[+t1.8]=TRiP.JF03417}attP2* | BL31983 |
| *w1118 P{GD2693}v37295* | VDRC 37295 |
| *y[1] v[1]; P{y[+t7.7] v[+t1.8]=TRiP.JF01469}attP2* | BL31676 |
| *y[1] sc[\*] v[1] sev[21]; P{y[+t7.7] v[+t1.8]=TRiP.HMS00868}attP2* | BL33923 |
| *w1118; P{GD10301}v25780* | VDRC 25780 |
| *w1118; P{GD993}v2796* | VDRC 2796 |
| *y[1] sc[\*] v[1] sev[21]; P{y[+t7.7] v[+t1.8]=TRiP.HMS01082}attP2* | BL33744 |
| *P{KK101479}VIE-260B* | VDRC 103582 |
| *y[1] sc[\*] v[1] sev[21]; P{y[+t7.7] v[+t1.8]=TRiP.HMS00530}attP2* | BL33042 |
| *w1118; P{GD7563}v20177* | VDRC 20177 |
| *y[1] v[1]; P{y[+t7.7] v[+t1.8]=TRiP.JF03250}attP2* | BL29571 |
| *y[1] v[1]; P{y[+t7.7] v[+t1.8]=TRiP.JF01843}attP2* | BL25825 |
| y[1] sc[*] v[1] sev[21]; P{y[+t7.7] v[+t1.8]=TRiP.HMS01838}attP2/TM3, Sb[1] | Bl38369 |
| *y[1] sc[\*] v[1] sev[21]; P{y[+t7.7] v[+t1.8]=TRiP.HMS00651}attP2* | BL32864 |
| *y[1] sc[\*] v[1] sev[21]; P{y[+t7.7] v[+t1.8]=TRiP.HMS01063}attP2* | BL34589 |
| *y[1] v[1]; P{y[+t7.7] v[+t1.8]=TRiP.JF01413}attP2* | BL31628 |
| *y[1] v[1]; P{y[+t7.7] v[+t1.8]=TRiP.JF02696}attP2* | BL27545 |
| *w1118; P{GD4545}v13322* | VDRC 13322 |
| *y[1] v[1]; P{y[+t7.7] v[+t1.8]=TRiP.HMS02444}attP40* | BL42609 |
| *[1] v[1]; P{y[+t7.7] v[+t1.8]=TRiP.JF01473}attP2/TM3, Ser[1]* | BL31680 |
| *y[1] v[1]; P{y[+t7.7] v[+t1.8]=TRiP.JF01228}attP2* | BL31467 |
| *y[1] v[1]; P{y[+t7.7] v[+t1.8]=TRiP.JF01229}attP2* | BL31468 |
| *P{KK100803}VIE-260B* | VDRC 108853 |
| *UAS-Sli/II* | J. Hildebrand and C. Klämbt unpublished |
| *UAS-Sli/III* | J. Hildebrand and C. Klämbt unpublished |
| *P{VT017411-GAL4}attP2* | VDRC 38233 |
| *y[1] sc[\*] v[1] sev[21]; P{y[+t7.7] v[+t1.8]=TRiP.HMS05836}attP40* | BL67975 |
| *y[1] sc[\*] v[1] sev[21]; P{y[+t7.7] v[+t1.8]=TRiP.HMS00146}attP2* | BL34831 |
| *y[1] sc[\*] v[1] sev[21]; P{y[+t7.7] v[+t1.8]=TRiP.GL00513}attP40* | BL36094 |
| *w1118; P{GD4265}v15709* | VDRC 15709 |
| *y[1] sc[\*] v[1] sev[21]; P{y[+t7.7] v[+t1.8]=TRiP.HMS00433}attP2* | BL34956 |
| *y[1] v[1]; P{y[+t7.7] v[+t1.8]=TRiP.JF01054}attP2* | BL31504 |
| *y[1] sc[\*] v[1] sev[21]; P{y[+t7.7] v[+t1.8]=TRiP.HMS05426}attP40* | BL66960 |
| *y[1] v[1]; P{y[+t7.7] v[+t1.8]=TRiP.JF02546}attP2* | BL27258 |
| *w1118; P{GD3427}v9152* | VDRC 9152 |
| *w1118; P{GD5007}v13351* | VDRC 13351 |
| *y[1] v[1]; P{y[+t7.7] v[+t1.8]=TRiP.JF03119}attP2/TM3, Sb[1]* | BL31965 |
| *y[1] v[1]; P{y[+t7.7] v[+t1.8]=TRiP.HMS00041}attP2* | BL34067 |

### Immunohistochemistry

Whole-mount brains from Drosophila melanogaster at the indicated developmental stages were dissected, fixed, and immunostained according to standard protocols. For pupal staging, white prepupae (0 h APF) were collected and maintained in a humidified chamber at 25 °C until the desired developmental age was reached. Primary and secondary antibodies used for immunohistochemical staining, including their host species, fluorophore conjugation, working dilutions, and sources, are listed below. All images were acquired using a Zeiss LSM 880 confocal microscope (Carl Zeiss).

| **Name antigen** | **Host animal** | **Conjugation** | **Dilution** | **Source** |
|---|---|---|---|---|
| **primary antibodies** |  |  |  |  |
| Sex-lethal (Sxl, M18) | mouse | - | 1:1000 | Hybridoma |
| dsRed | rabbit | - | 1:1000 | Takara |
| Repo | guinea pig | - | 1:1000 | B. Altenheim |
| EcR-A | mouse | - | 1:50 | Hybridoma |
| EcR-B1 | mouse | - | 1:50 | Hybridoma |
| EcR-common 1 | mouse | - | 1:50 | Hybridoma |
| EcR-common 2 | mouse | - | 1:50 | Hybridoma |
| GFP | rabbit | - | 1:1000 | Invitrogen |
| mCherry | rat | - | 1:1000 | Invitrogen |
| **secondary antibodies** |  |  |  |  |
| guineapig igG | Goat | Alexa Fluor® 488 | 1:1000 | Thermo Fischer |
| rabbit igG | Goat | Alexa Fluor® 568 | 1:1000 | Thermo Fischer |
| HRP | Goat | Alexa Fluor® 647 | 1:500 | Thermo Fischer |
| mouse igG | Goat | Alexa Fluor® 405 | 1:500 | Thermo Fischer |
| HRP | Goat | Alexa Fluor® 405 | 1:500 | Invitrogen |
| mouse igG | Goat | Alexa Fluor® 568 | 1:1000 | Thermo Fischer |
| guineapig igG | Goat | Alexa Fluor® 647 | 1:1000 | Thermo Fischer |
| rabbit igG | Goat | Alexa Fluor® 488 | 1:1000 | Thermo Fischer |
| rat igG | Goat | Alexa Fluor® 568 | 1:1000 | Thermo Fischer |

### Quantification of macrophage invasion using arivis Vision4D

For macrophage quantifications nuclei were labeled by *srpHemo-H2A-3xmCherry* and machine learning based analysis was performed as described in Winkler et al. 2025. RNAi controls shown in most figures are the combined quantifications of *UAS-Luciferase^dsNRA_BL31603^* and *UAS-Luciferase^V10_BL35788^*.

### Quantification of glial nuclei

The images acquired for macrophage quantification were also used to quantify the glial nuclei of selected genotypes. Quantification was performed using arivis Vision 4D/Pro. The pipeline included background correction, normalization and denoising of the 488 nm emission signal showing glial nuclei. Subsequently, glial nuclei objects were created using the Blob Finder operation (diameter: 1.8 µm; probability threshold: 28%; split sensitivity: 93%), performed plane-wise, facing connectivity and allowing holes. These objects were then filtered based on their size (30-1,300 µm³), their mean 568 intensity (>9) to dispense glial nuclei on peripheral nerves, and their mean 488 nm emission intensity (>=11 above image plane 35 and >=5 below image plane 35). These filters resulted in the segmentation of glial nuclei, which were then used for quantification. To quantify the BBB nuclei, the signal from the 488, 647 and 405 nm channels were summed using the image maths operation. The resulting signal/channel was then used by an intensity threshold segmenter to create an object representing the image background (method: simple; object type: dark; threshold: 0-1; full connectivity in X/Y). The resulting objects were filtered by size (>500,000 µm³) to remove smaller objects that were not part of the background. The objects were then closed using plane-wise 1-pixel smoothing to smooth the background segmentation. This background object was then used to calculate the distances of glial nuclei (center of the bounding box) and the background surface geometry. Nuclei with a distance of ≤7 µm were used for quantification. Importantly, the results of counting nuclei were manually checked and corrected in both cases to prevent counting nuclei in the eye discs and peripheral nerves.

### Quantification of the relative abundance of macrophages using dot blots

Single wandering third instar larvae of the following genotypes were homogenized on ice-cold RIPA buffer [control: *repo-Gal4, srpHemo-moe-3xmCherry.* Imd induction: *UAS-PGRP-LE; repo-Gal4, srpHemo-H2A-3xmCherry*]. The protein extract was centrifuged for 10 min at 13,000 rpm and supernatant was kept at 95°C for 5 min. 50 µl protein extract of a single larvae was used for six dot blots (Schleicher and Schüll, Germany), three technical replicates were used as normalization control (anti-Tubulin staining), three technical replicates were used to deduce the relative macrophage amount (anti-mCherry staining). The following antibodies were used: anti-dsRed (1:1,000, Takara), anti-Tubulin (AA4.3-s, Developmental Studies Hybridoma Bank), anti-rabbit Peroxidase-conjugated (1:7,500, Jackson Immunoresearch) and anti-mouse Peroxidase-conjugated (1:7,500, Jackson Immunoresearch). Each data point represents the mean of three technical replicates derived from a single L3 larva. Eight or more larvae were used per genotype. Outliers were identified using the ROUT calculation (Q = 0,1 %) of Graphpad Prism.

### EcR intensity measurements

The amount of EcR protein in glial nuclei of third-instar larvae was measured by quantifying the intensities following anti-EcR antibody staining. All samples were treated, dissected, stained and imaged as described above and kept in the dark until recording. Brains were always recorded at high resolution (16 bit) with identical laser intensities. Fluorescence intensities were analyzed using arivis Vision 4D/Pro (Zeiss). Glia nuclei were segmented as described above. The mean EcR antibody intensity of 30 surface glial nuclei per CNS was measured and subtracted from the mean background signal intensity measured in the neuropil region of the CNS, and this value was used for quantification. Five brains were analyzed for each genotype.

### mRNA expression measurements by RT-qPCR

Relative expression levels were measured via RT-qPCR. The CNS of third instar larvae or pupae with immunity induction were dissected. RNA was isolated using the RNeasy Mini Kit (Qiagen). The QuantiTect kit (Qiagen) was used to synthesize cDNA according to the manufacturer’s instructions. The TaqMan assay was performed using a qTower^3^ Real-Time PCR Thermal Cycler (Analytic Jena) and Universal PCR Master Mix II (Life Technologies). *RpL32* was used as a housekeeping gene. For all samples, a minimum of four biological replicates were analyzed

| **Gene** | **Taqman gene expression assay** |
|---|---|
| *Rpl32* | Dm02151827_g1 |
| *PGRP-LE* | Dm01839231_g1 |

---

**Figure S1 Infiltration sex difference is prominent in control conditions**

(**A**) Quantification of macrophage numbers in brains of 17-24 h APF animals upon immunity induction (*repo-Gal4 > UAS-PGRP-LE*) and concomitant pan-glial expression of control dsRNA constructs (*UAS-LacZ^dsRNA^*; *UAS-LexA^dsRNA_BL67947^*; *UAS-Luciferase^V10_BL35788^*; *Luciferase^dsRNA_BL31603^; UAS-ppk26^dsRNA_BL25825^; UAS-TrpA1^dsRNA_BL31504^; UAS-para^dsRNA_BL33923^; UAS-para^dsRNA_BL31676^*). (**B**) Combined RNAi controls (*UAS-Luciferase^V10_BL35788^* and *UAS-Luciferase^dsRNA_BL31603^*) are shown together with silencing of *msl-2* (*UAS-msl-2^dsRNA_BL35390^*), *stg* (*UAS-stg^dsRNA_BL34831^*) and *polo* (*UAS-polo^dsRNA_BL33042^*). For n see Table S1, statistics: Mann-Whitney with p-values of * ≤ 0.05; **≤ 0.01; *** ≤ 0.001, **** ≤ 0.0001

**Figure S2 Repo nuclei quantifications of chosen conditions**

(**A-F**) Quantification of whole CNS and BBB associated Repo-positive nuclei of 17-24 h APF old brain upon immunity induction (*repo-Gal4 > UAS-PGRP-LE*) and concomitant pan-glial knockdown conditions as indicated. n = 4-11. Statistics: Mann-Whitney with p-values of * ≤ 0.05; **≤ 0.01; *** ≤ 0.001, **** ≤ 0.0001.

**Table S1 Candidates analyzed in this study**

Candidates are alphabetically listed. Candidate knockdown (KD) or overexpression (OE) constructs were crossed to males of the screening stock [*UAS PGRP LE/II; repo Gal4/TM6,tub Gal80*]. The origin of the fly stocks is indicated. Adult brain glial expression patterns were deduced from (Davie et al., 2018). They are classified as pan-glial (Ubi), surface glial cells (BBB), perineurial glia (PG), subperineurial glia (SPG), ensheathing glia (EG), astrocyte-like glia (ALG) and cortex glia (CG). Rows highlighted in grey indicate genes with sexually dimorphic expression (according to Lama et al., 2022).

